# Spatial Modeling of Primordial Follicle Depletion

**DOI:** 10.64898/2026.12.23.776416

**Authors:** Ethan Y. Yin, Sarahna A. Moyd, Audrey J. Gaskins, Shuo Xiao, Qiang Zhang

**Author notes:** Corresponding author: Qiang Zhang Gangarosa Department of Environmental Health, Rollins School of Public Health, Emory University, 1518 Clifton Rd NE, Atlanta, GA 30322, USA.

## Abstract

The ovarian reserve, defined as the population of primordial follicles established at birth, plays a pivotal role in sustaining women’s reproductive lifespan. This reserve diminishes over a woman’s lifetime, eventually leading to menopause. Within the ovary, the depletion of primordial follicles is spatially uneven, exhibiting radial and clustering patterns. The depletion results from both follicle death and activation, which is regulated by local autocrine and paracrine signals in the ovary. How these regulations lead to the spatial ovarian aging patterns is incompletely understood. Here, we examined this question by developing a mechanistically based 3D computational model of primordial follicle death and activation using the CompuCell3D platform. The spatial ovary model consists of primordial follicles as non-growing follicles (NGF) and early growing follicles (GF). Both NGF and GF are subject to first-order death. NGF-to-GF activation, i.e., the initial recruitment of primordial follicles, is controlled by two local factors: (1) an NGF-derived inhibitory factor (PDIF) which, by diffusion, can reach nearby NGFs to inhibit their activation in an incoherent feedforward manner, and (2) GF-secreted anti-Müllerian hormone (AMH) which, also by diffusion, reaches NGFs to inhibit their activation in a negative feedback manner. This model recapitulated the characteristic biphasic trajectory of age-dependent NGF depletion and the temporal bell-shaped AMH rise and fall. Stochastic simulations captured one of the two spatial patterns of primordial follicle depletion: initial NGF depletion is primarily limited in the inner cortex, but as the ovary ages, the depletion propagates radially outward towards the ovarian surface. While virtual knockout of either PDIF or AMH resulted in accelerated NGF loss, the radial depletion pattern disappeared when PDIF, not AMH, was removed. Small NGF clusters emerge at older ages only when PDIF is the predominant factor inhibiting NGF-to-GF activation. These results support that while AMH-mediated feedback inhibition of initial follicle recruitment is important for maintaining the overall ovarian reserve, spatial ovarian aging patterns require a feedforward inhibition by a primordial follicle-derived secretory signal. The virtual ovary model provides valuable mechanistic insights into the spatial regulation of the ovarian reserve.

## Introduction

Women are born with a finite number of primordial follicles in the ovaries that are believed to be non-renewable and make up the ovarian reserve. Through a woman’s lifetime, these quiescent non-growing follicles (NGF) are gradually depleted, either through death or activation into growing follicles (GF). Upon activation, primordial follicles will sequentially grow into primary, secondary, and early antral follicles, constituting the gonadotropin-independent phase of folliculogenesis. In the presence of follicle-stimulating hormone (FSH), small antral follicles further grow into large antral follicles, among which one is selected to become the dominant follicle destined for ovulation in women. The depletion of the ovarian reserve is not linear over time. The logarithm of the number of primordial follicles remaining exhibits a slow decline from birth to late 30s, followed by a faster decline through menopause (Faddy et al. 1992, Scheffer et al. 1999, Hansen et al. 2008, Broekmans et al. 2009, Wallace and Kelsey 2010). By early 30s, approximately 10% of the ovarian reserve remains; when only about one thousand primordial follicles remain across the two ovaries, menopause ensues (Richardson et al. 1987, Faddy and Gosden 1996, Gosden and Faddy 1998). This ovarian aging process varies considerably among individuals and is influenced by both genetic and exogenous factors, including pharmaceuticals and environmental pollutants (Lee 2025).

The depletion of primordial follicles is heterogenous within the ovary and appears to follow distinct spatial patterns, including clustering and radial directionality. Studies in human ovaries have shown that primordial follicles are unevenly depleted in the cortex and tend to appear as small clusters at older ages (Schmidt et al. 2003, Gaytan et al. 2015, Schenck et al. 2021). Similar clustering patterns were also observed in the ovaries of aged mice (Faire et al. 2015, Gaytan et al. 2015, Feng et al. 2017). Greater local crowding of primordial follicles is associated with a lower probability of follicle growth in both mice and humans (Da Silva-Buttkus et al. 2009, Gaytan et al. 2015). Moreover, the probability of follicle growth appears to follow a radial pattern. A number of mouse studies observed that primordial follicles tend to be distributed in the cortex region near the surface, whereas growing follicles are distributed deeper in the cortex (Byskov et al. 1997, Da Silva-Buttkus et al. 2009, Faire et al. 2015, Feng et al. 2017). While it is possible that activated follicles may grow inward, this radial gradient also suggests that primordial follicles residing deeper in the cortex and away from the ovarian surface are more likely to be activated to GFs (Da Silva-Buttkus et al. 2009). Together, the clustering and radial distribution pattern indicate that both local primordial follicle density and their positions within the cortex may contribute to the regulation of ovarian reserve.

The depletion of the ovarian reserve is regulated by local autocrine and paracrine signals which control whether primordial follicles remain quiescent or initiate growth. One such signal, anti-Müllerian hormone (AMH), is produced by the granulosa cells of GFs including primary, secondary, and small antral follicles (Durlinger et al. 2002, Carlsson et al. 2006). AMH inhibits the initial recruitment of primordial follicles as a paracrine feedback signal from GFs. AMH also decreases the sensitivity of antral follicles to the cyclic recruitment by FSH (Durlinger et al. 2001). Another inhibitory factor, secreted by primordial follicles, has been suggested, which acts as an autocrine/paracrine signal to block the activation of primordial follicles in an incoherent feedforward manner (Da Silva-Buttkus et al. 2009, Schenck et al. 2021). Although its molecular identity remains to be determined, experimental evidence strongly suggests the existence of such a primordial follicle-derived inhibitory factor (PDIF), including (1) primordial follicles in higher density areas are less likely to be activated (Hirshfield 1994, Da Silva-Buttkus et al. 2009); and (2) cluster formation of primordial follicles at older age (Schmidt et al. 2003, Faire et al. 2015, Gaytan et al. 2015, Feng et al. 2017, Schenck et al. 2021).

The age-dependent nonlinear depletion of primordial follicles has been described with empirical mathematical equations (Faddy et al. 1992, Hansen et al. 2008, Wallace and Kelsey 2010), and more recently, mechanistically based models (Johnson et al. 2022, Moyd et al. 2025). However, the spatial pattern of primordial follicle depletion is not well understood from a modeling perspective. Limited attempts have been made to understand some mechanistic aspects of the radial activation pattern and clustering effect (Da Silva-Buttkus et al. 2009, Schenck et al. 2021). In this study, we present a virtual ovary model that describes the inhibitory control of initial recruitment by NGF- and GF-derived diffusive signals, which provides mechanistic insights into the spatial regulation of the depletion of the ovarian reserve.

## Methods

### Spatial setup of the virtual ovary model

#### Ovary anatomy

A typical human ovary in adult women is about 3 x 2 x 1 cm^3^ (Gibson and Mahdy 2024) in dimension. Within an ovary, the cortex houses the primordial and early-stage growing follicles, whereas more advanced growing follicles are located deeper within the cortex, near the cortico-medullary boundary. The medulla occupies the central portion of the ovary and is characterized by abundant vasculature and loose connective tissue. The cortex is encapsulated by a dense layer of connective tissue named tunica albuginea, which is covered by a layer of germinal epithelium that belongs to the abdominal peritoneum. The diameter of a primordial follicle is about 0.035 ± 0.006 mm (mean ± sd) (Gougeon and Chainy 1987). Assuming homogeneous follicle distribution, a linear density of about 6-12 primordial follicles per mm can be estimated in the ovary of neonates (Geber et al. 2012). Therefore, the average distance between the centers of two neighboring primordial follicles is about 0.08-0.17 mm.

#### Modeling ovarian wall, cortex, and medulla

Based on the information above, the spatial configuration of the modeled ovary containing NGF and GF is as follows on the CompuCell3D simulation platform (Swat et al. 2012). The dimension of the simulated space is 350 × 263 × 210 pixels. A Wall is defined as a layer of 2-3 pixels thick to represent tunica albuginea. The Wall was produced using the Fibonacci sphere algorithm to achieve a uniform distribution of pixels on a spherical space. This algorithm uses the golden angle in radians (*θ_golden_*) as defined by 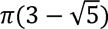 to distribute a preset number of pixels (N) evenly across the surface. For each point, *i* ∈ [0, *N* − 1], the normalized height y is calculated by 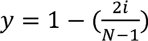. The radius at each y is then 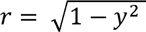. For each point, the continuous spiral angle (*θ*) is calculated: *θ* = *i x θ_golden_*. The cylindrical coordinates are then converted back into Cartesian coordinates: *x* = *r* cos(*θ*), *y* = *r* sin (*θ*). To adapt the pixels to an ellipsoidal shape instead of a perfect sphere, we scaled the x-y-z dimensions to 322, 242, and 193 pixels, respectively. The Medulla occupies a central ellipsoidal space of 126 *x* 95 *x* 76 pixels, defined by 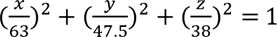. The space between the outer boundary of the Medulla and the Wall is the Cortex.

#### Spatial follicle initialization

In the present study, the ovarian follicles were split into two broad categories based on their developmental stages: all primordial follicles are considered as the ovarian reserve and referred to as NGF, and all follicles past that stage but before reaching the class 6 antral follicle are called GF. Potential NGF locations were spaced four pixels apart along each axis with each NGF occupying a single pixel. A random integer from −1, 0, or 1 was then added to each x-y-z coordinate to introduce small variations in follicle positions. If the new coordinate satisfies the following conditions: 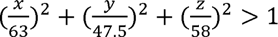 (outside the Medulla), and 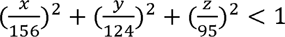 (inside the Wall); then an NGF was assigned to that coordinate occupying a single pixel. The approach produced a homogeneous but random distribution of NGFs in the cortex space, with the average ratio between the distance and the diameter of NGF close to 4:1, which is comparable to the density observed in the literature (Gougeon and Chainy 1987, Geber et al. 2012). An NGF can be activated to become a GF, which will grow up to 100 pixels in volume, representing a small early antral follicle.

### AMH and PDIF secretion and diffusion, and sensing by NGF

The activation of NGF into GF follows a regulatory scheme involving two inhibitory factors, PDIF and AMH, as we previously presented (Moyd et al. 2025), recast in a spatial setting. Briefly, an NGF secretes PDIF, which diffuses in the cortex and medulla space and is degraded along the way. A GF secretes AMH, which also diffuses in the cortex and medulla space and is degraded along the way. Both PDIF and AMH stop diffusion when they reach the Wall (i.e., tunica albuginea). Both PDIF and AMH inhibit the activation of NGF into GF. The inhibitory action of PDIF is both autocrine and paracrine yet overall forms an incoherent feedforward motif with NGF in terms of regulating the probability of GF formation. The inhibitory action of AMH is of paracrine nature and forms a negative feedback motif in terms of regulating the probability of GF formation. The concentrations of both factors around an NGF are sensed via the *amountSeenByCell()* function in CompuCell3D and used to control the activation probability of NGF. NGFs undergo first-order death (*k*_0_). GFs reaching 100 pixel^3^ also disappear via first-order process (*k*_3_), which represents collectively atresia and growth into larger, non-AMH-secreting antral follicles.

### Sensitivity analysis

Local sensitivity analyses were conducted to describe the influence of model parameters on NGF count at a given age. This was performed by increasing and decreasing one parameter at a time by 1% from the default value and calculating the normalized sensitivity coefficient for each endpoint by averaging the normalized percentage changes of the endpoints in both directions.

### Equations, parameterization, programming language, and code sharing

The equations and parameter values are provided in Table S1 and S2, respectively. The virtual ovarian model was constructed and simulated as a hybrid, agent-based stochastic model in CompuCell3D, a platform for simulating multi-cellular behaviors and interactions based on the Glazier-Graner-Hogeweg approach (Swat et al. 2012). The fates of NGF and GF as depicted in Fig. 1 were simulated by using the Gillespie’s stochastic algorithm implemented in Tellurium conforming to the Antimony notation (Gillespie 1977, Choi et al. 2018). All simulations were run on a timescale such that one Monte Carlo step (MCS) is equivalent to 10 days. Variables related to each follicle were saved in plain text files which were updated every 10 MCS. The CompuCell3D model files containing the parameter values and Python script for analysis of simulated data are available at https://github.com/pulsatility/2026-Spatial-Ovarian-Aging-Model.git.

**Figure 1.**
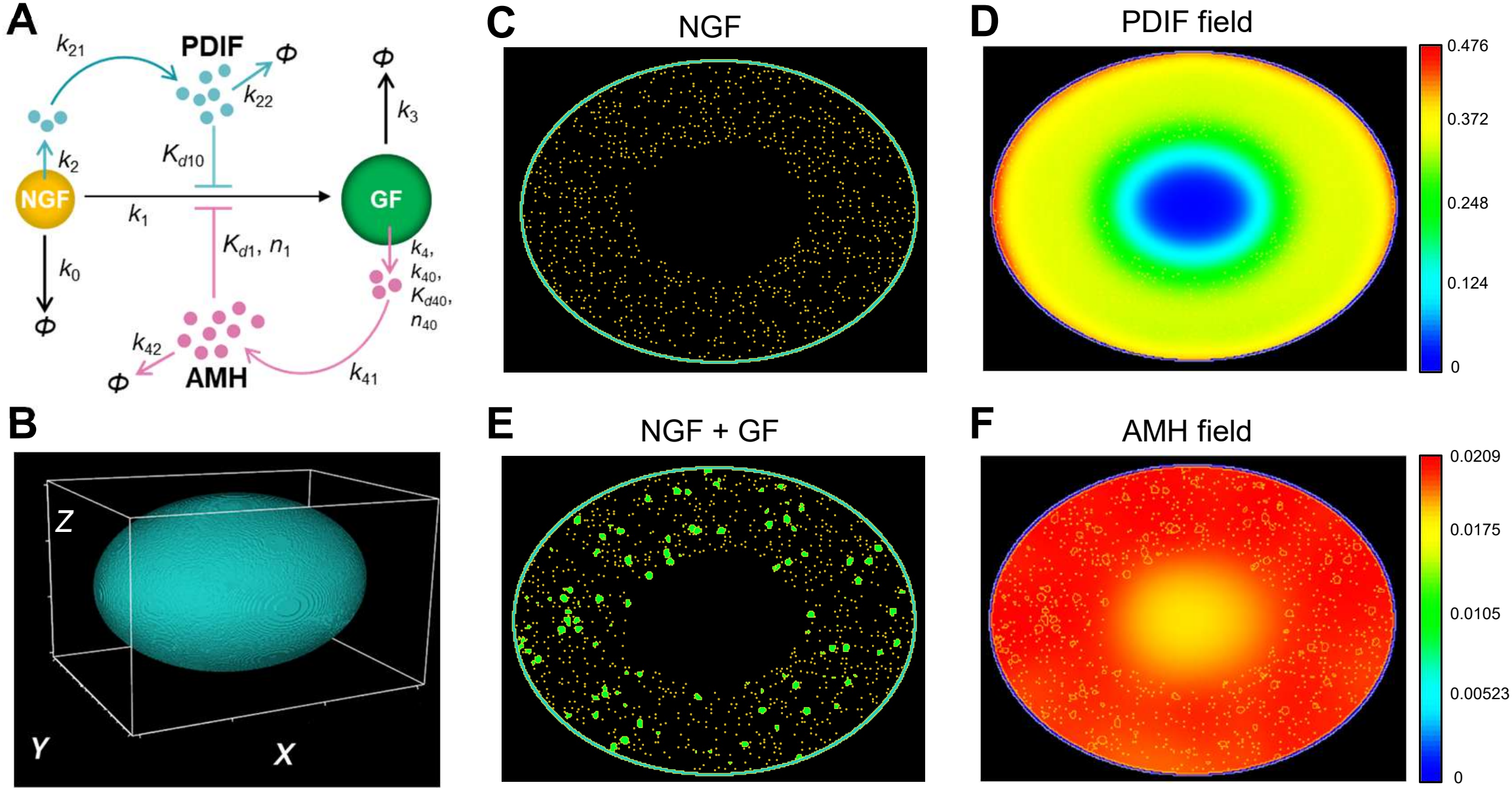
The spatial ovarian aging model and initial layout at birth. **(A)** Schematic illustration of the mechanistic model that describes the fate of NGF and GF as regulated by PDIF and AMH. **(B)** 3D view of a simulated ovary showing surface germinal epithelia (turquoise). **(C)** Initial NGF in a 2D slice of x-y plane cross-sectioned at z = 105 (after 300 MCS simulation when the PDIF field has reached steady state in the absence of death and activation of NGF). Yellow dots: NGF, turquoise ellipse: germinal epithelia. **(D)** PDIF field, **(E)** NGF (small yellow dots) and GF (large green dots), **(F)** AMH field in the same 2D slice as (C).

## Results

### Follicle distribution and gradient fields at birth

The mechanistic model that describes the fate of NGF and GF regulated by PDIF and AMH is schematically illustrated in Fig. 1A. We simulated a 3D space of 350 x 263 x 210 pixels, in which the ovary occupies an ellipsoidal space of 322 x 242 x 193 pixels, representing a similar dimension in cm in real physical space. A 3D image of a simulated ovary with the surface germinal epithelia is shown in Fig. 1B. The NGFs at birth (prior to any occurrences of death) in one simulated instance, as represented by a 2D slice of x-y plane at z = 105, is shown in Fig. 1C. The initial follicles are distributed in the cortex, while no follicles were in the center (which represents the medulla). The field of PDIF is secreted by NGF and exhibits a radial gradient where the concentration is highest underneath the epithelia and lowest in the medullar space (Fig. 1D). The GFs at birth are scattered throughout the cortex in the same 2D slice as above (Fig. 1E). The field of AMH is secreted by GF and is largely homogeneous in the cortex, except in the medullar space which has lower levels (Fig. 1F).

### Nonlinear depletion, death, and activation of NGF

With the initial condition at birth as shown in Fig. 1, we ran the model to simulate 65 years of life. The simulated number of NGFs in the ovary declines in a biphasic manner on a semi-log Y scale (Fig. 2A, blue line), recapitulating the trends observed in women’s ovaries reasonably well (Fig. 2A, green dots). The initial phase is largely linear, starting from birth to about 37 years of age, at which only about 5% NGF remain. This percentage reduction matches the human data (Wallace and Kelsey 2010), where the number of NGF decreases from an average of 320k at birth to about 16k at age 37. The second phase is also linear but with a steeper slope, and by the age of 50 years, the fraction of NGF remaining is 0.15%, equivalent to about 500 follicles per ovary on average. Since our model is stochastic, we performed additional simulations with the same initial conditions, and the NGF depletion curves were similar (Fig. S1). The decline of GFs also exhibits a biphasic pattern (Fig. 2A, orange line). However, the first phase is much less steep than that of NGF, reducing GF by about 4-fold versus the 20-fold reduction of NGF. In contrast, the second phase has a steep slope similar to that of NGF. NGFs are depleted through two processes, death and activation. From birth to early twenties, death dominates this stage of NGF depletion (Fig. 2B). At approximately 23 years of age, death is overtaken by activation, which remains as the main route of NGF depletion through menopause.

**Figure 2.**
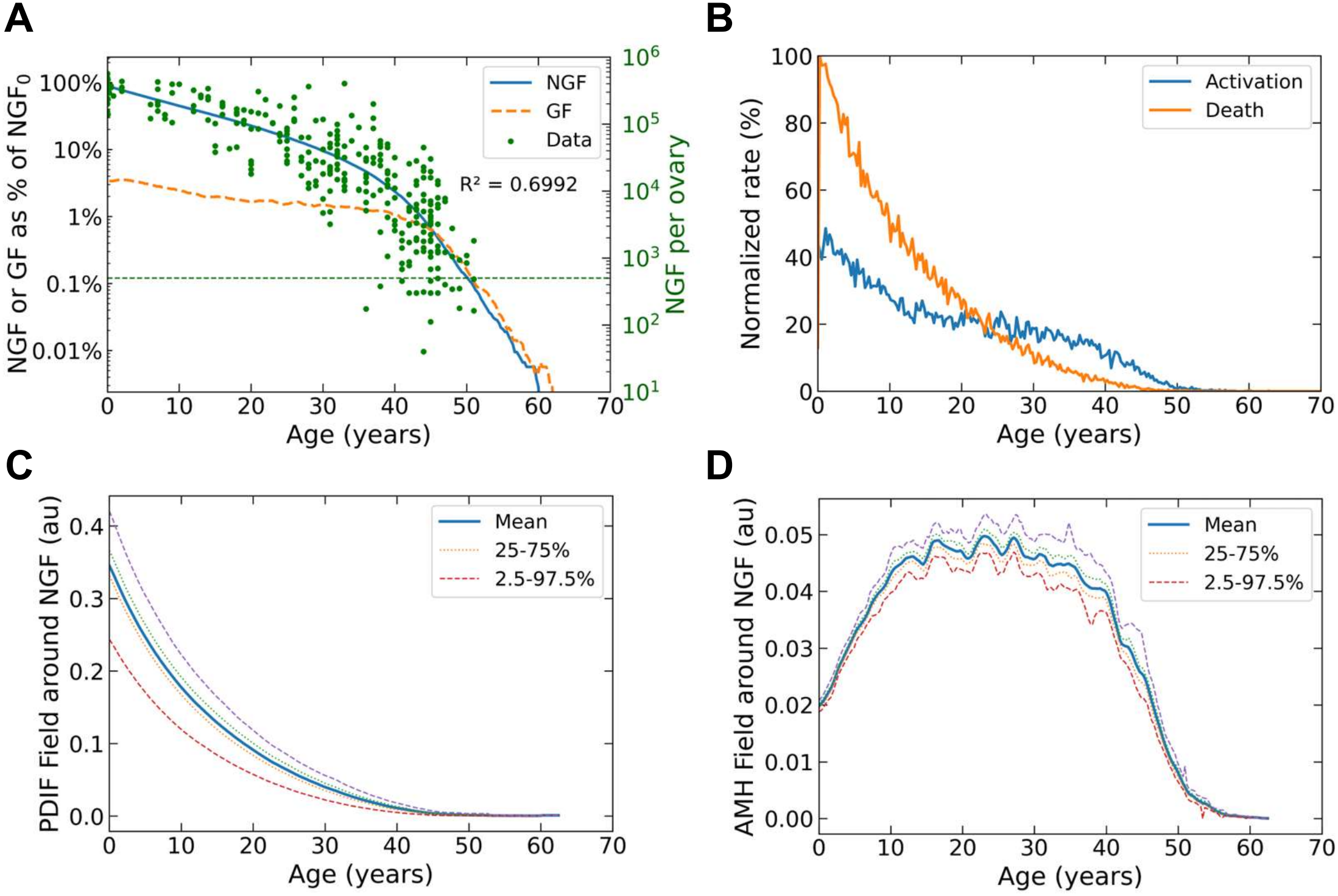
Simulated dynamics of NGF, GF, PDIF, and AMH of ovarian aging model. **(A)** Depletion of NGF and GF overlayed on human NGF data (Wallace and Kelsey 2010) as indicated. The simulated NGF and GF numbers are normalized to NGF_0_. **(B)** Normalized activation and death rates of NGF as indicated. **(C)** Mean and percentile range of PDIF field around each NGF as indicated. **(D)** Mean and percentile range of AMH field around each NGF as indicated. a.u.: arbitrary unit.

PDIF concentrations at NGF locations decline alongside the progressive loss of NGFs (Fig. 2C). In contrast, AMH concentrations follow a bell-shaped trajectory, increasing from birth to a broad peak in early adulthood before declining to low levels as the reserve approaches exhaustion (Fig. 2D). Thus, although NGF number decreases throughout the simulation, local AMH concentrations initially increase before declining later in life. This temporal profile mirrors what has been observed with the circulating AMH levels in women (Kelsey et al. 2011, Lie Fong et al. 2012).

### Sensitivity Analysis

We next examined the sensitivity of NGF depletion to changes in model parameters. Each parameter was varied individually by 20% above and below its default value, and normalized sensitivity coefficients were calculated for the number of NGFs remaining at ages 20 and 40, averaging the results of two simulations for each condition (Fig. 3). At age 20, the PDIF degradation rate constant *k*_22_ is the most sensitivity parameter with a normalized sensitivity coefficient (NSC) of −1.7, followed by the NGF death rate constant *k*_0_, at −1.0 (Fig. 3A). These two negative values indicate that increasing either parameter reduces the remaining NGF population. The remaining parameters have much smaller influence on NGF. At age 40, *k*_22_ and *k*_0_ remain as the most sensitive parameters, reaching −6.7 and −4.3, respectively, indicating that small percentage changes lead to a much larger percentage change in NGF count (Fig. 3B). The activation rate constant *k*_1_ has NSC of −2.3, similar to that of the AMH degradation rate constant *k*_42_ and inhibition constant *Kd*_1_. The AMH secretion rate constant *k*_4_ and PDIF secretion rate constant *k*_2_ have similar positive coefficients at 2.2 and 2.1, respectively. The NSC values of the PDIF inhibition constant *Kd*_10_, GF atresia rate constant *k*_3_, and age-dependent AMH secretion constant *Kd*_40_ are −2.1, −2.0, and −1.7, respectively. In comparison, the diffusion coefficients of PDIF and AMH, *k*_21_ and *k*_41_, have negligible effect on NGF abundance. Taken together, these results indicate that the number of NGFs remaining is more sensitive to variations in many parameters at older ages compared to younger ages.

**Figure 3.**
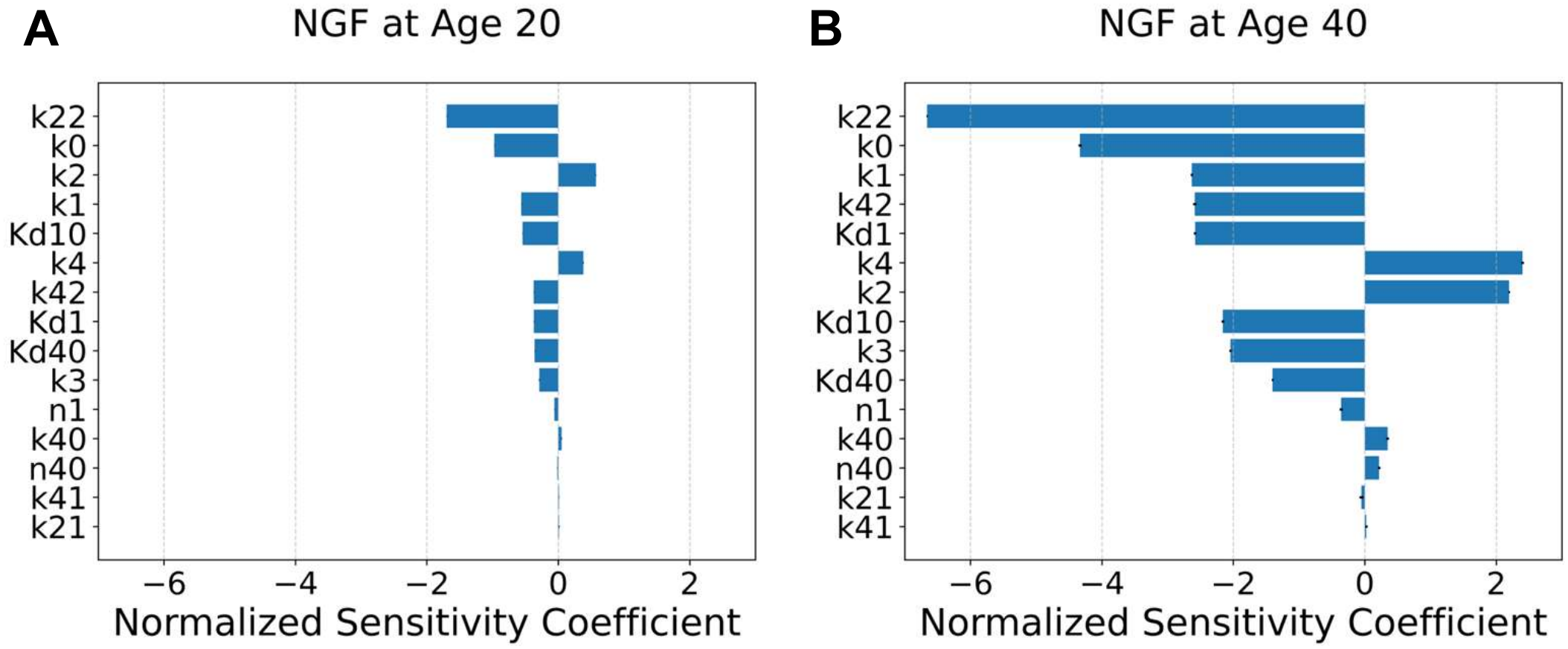
Sensitivity Analysis for NGF at age 20 (A) and 40 (B). Results shown are average of two simulations by varying each parameter by 20% above and below default values.

### Spatial pattern of NGF depletion

We next examined the spatial pattern of NGF depletion. 2D slice of the central x-y plane (at z=105) of the virtual ovary shows that the numbers of GF and NGF decrease stochastically from birth through 15, 30, and 50 years (Fig. 4A). With the depletion of NGF, the gradient field of PDIF diminishes gradually (Fig. 4B) and becomes more localized at the age of 50. A similar spatial pattern also occurs to the AMH field (Fig. 4C). To assess whether NGFs are depleted in a spatially heterogenous manner, the Ripley’s L test was performed to calculate the level of randomness within a set of points at a given radius. The test did not provide evidence supporting NGF cluster at older age (Fig. 4D). To assess whether NGF is depleted at different rates in the cortex near the medulla vs. near the surface epithelia, we computed the local density of NGFs. The result supports that NGFs deplete at a faster rate near the medulla compared to near the surface epithelia, giving rise to a radial density gradient of NGF toward older ages (Fig. 4E).

**Figure 4.**
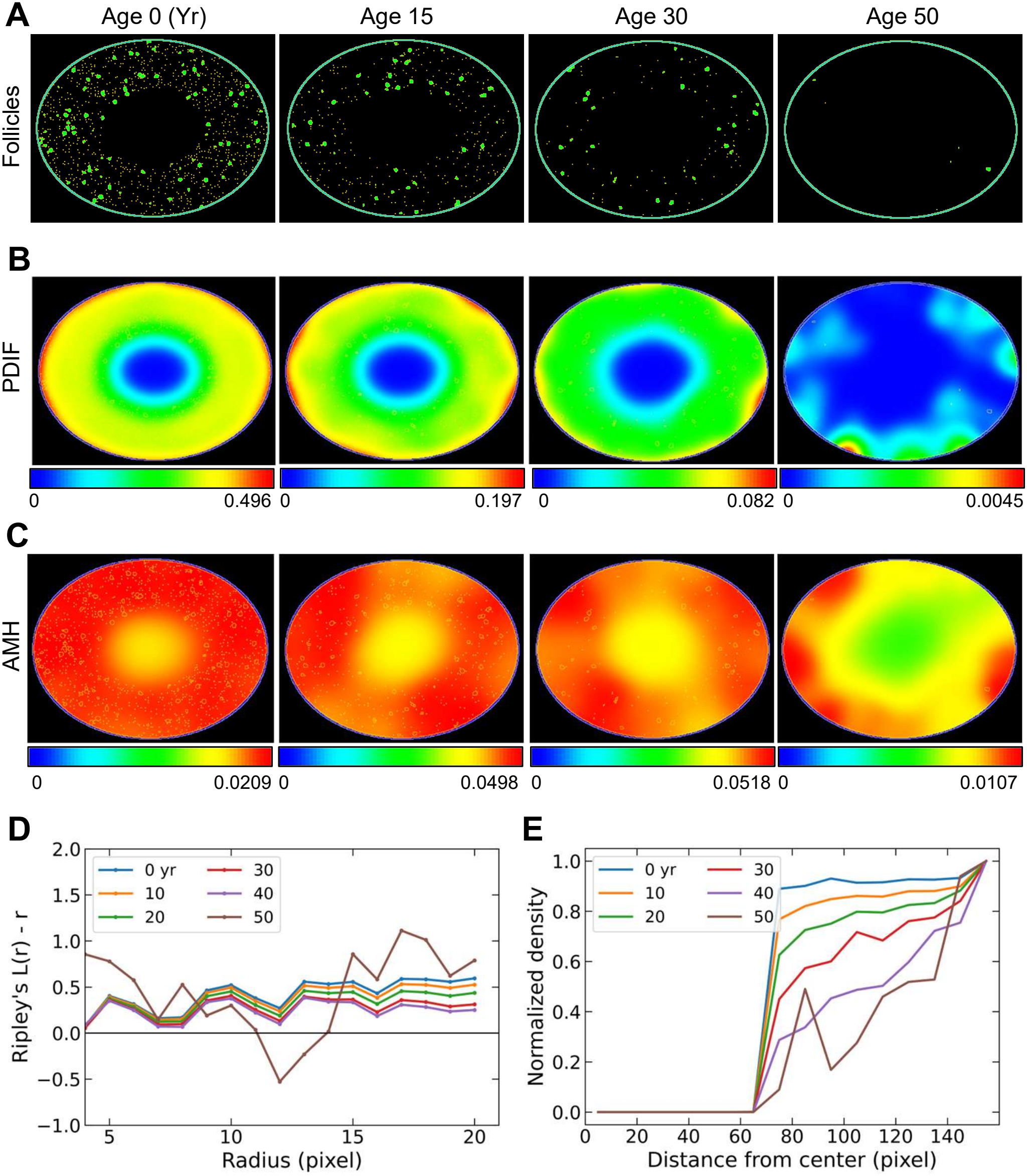
Spatial pattern of NGF depletion. **(A)** NGF (small yellow dots) and GF (large green dots), **(B)** PDIF field, **(C)** AMH field at ages 0, 15, 30, and 50 as indicated. **(D)** Ripley’s L test for clustering effect and **(E)** Radial density of NGF (computed within a 20-pixel-thick concentric shell) at ages 0, 10, 20, 30, 40, 50 as indicated.

### Identify whether PDIF or AMH mediates the radial effect

We first explored the scenario where PDIF production is completely blocked, by setting its secretion rate constant *k*_2_ to 0. As expected, NGF depletion accelerates tremendously, reaching 500 around age 30 (Fig. 5A). The biphasic pattern is mostly lost, and though the number of GFs increases by more than 10-fold at birth, its number declines almost as fast as NGF. This is due to a marked increase in activation with the loss of PDIF (Fig. 5B). In the absence of PDIF production, the progressive formation of the NGF radial gradient is much less apparent, and the radial density profile remains comparatively flat before the reserve reaches severe depletion (Fig. 5C).

**Figure 5.**
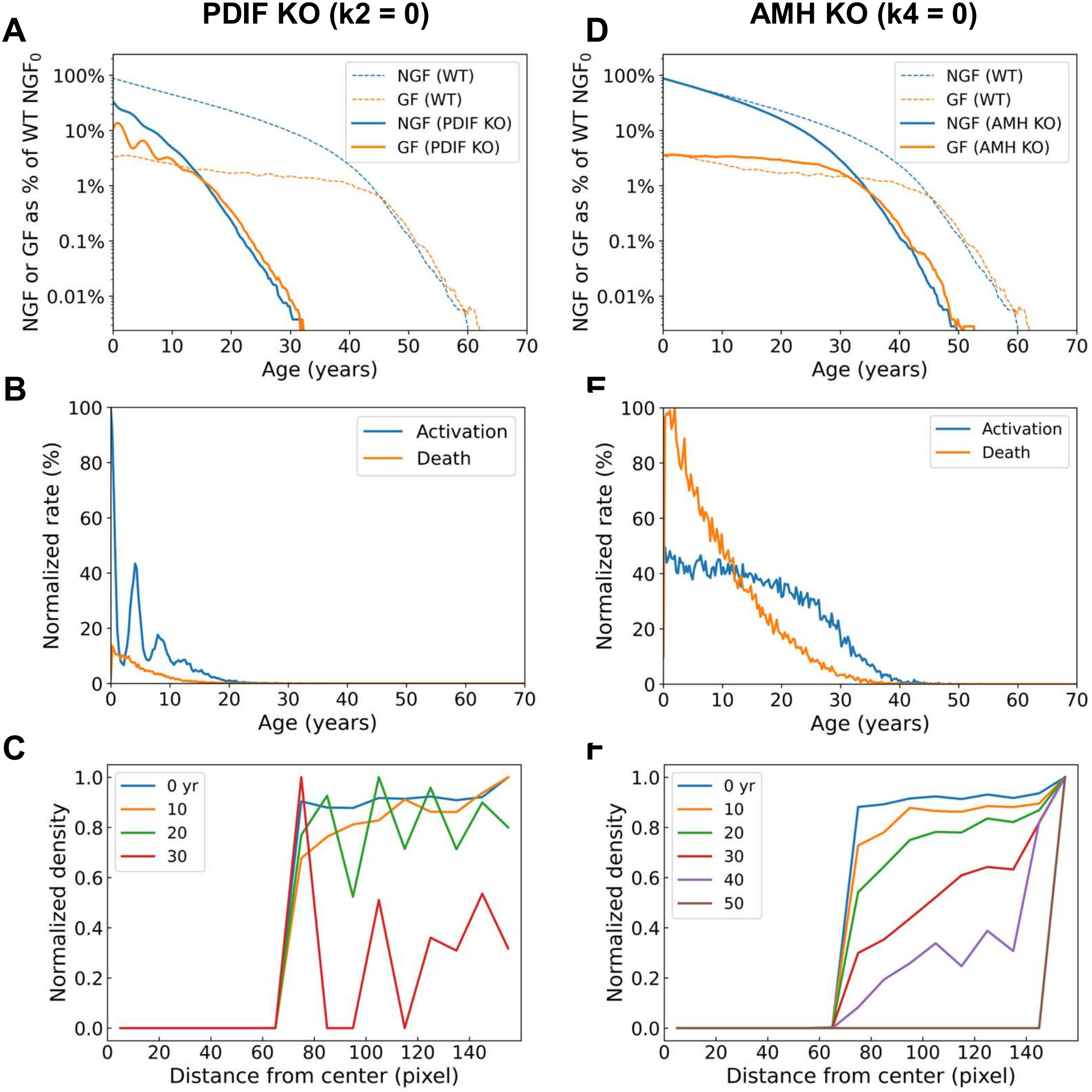
Effects of blocking PDIF or AMH production. **(A-C)** Effect of blocking PDIF production by setting *k*_2_=0 on (A) NGF, GF, (B) NGF activation and death rates, and (C) radial density of NGF at different ages as indicated. **(D-F)** Effect of blocking AMH production by setting *k*_4_=0 on (D) NGF, GF, (E) NGF activation and death rates, and (F) radial density of NGF at different ages as indicated. WT: wild type. KO: knock-out.

We next explored the scenario when AMH production is completely blocked, by setting its secretion rate constant *k*_4_ to 0. In the absence of AMH, NGF depletion also accelerates, yet more moderately compared to PDIF production inhibition, reaching approximately 500 around age 40 (Fig. 5D). The biphasic pattern remains, however the first phase slightly shortens to about 25 years followed by a steeper second phase. GF retains a strong biphasic pattern, with a relatively flat first phase. The activation and death rates switch predominance around 13 years (Fig. 5E), which is ten years earlier than when AMH production is present. In the absence of AMH, the spatial radial depletion pattern remains (Fig. 5F).

### Identify whether PDIF or AMH mediates the clustering effect

Since the 3D model is unable to produce clustering effects towards older ages, we argue that when the total number of NGFs depletes to about 100 in our space configuration, there may not be enough NGFs in the 3D space to produce reliable clustering results due to stochasticity. Therefore, we next implemented a 2D model (which has a higher effective density of initial NGFs than the 3D model) to examine whether a clustering pattern would emerge in this setting. Overall, the 2D model also recapitulates the biphasic NGF depletion pattern and the temporal profiles of PDIF and AMH as the 3D model (Fig. S2A–D). The radial depletion pattern is also preserved (Fig. S2F). However, Ripley’s L(r) − r values remain close to zero over the radius range examined (Fig. S2E), indicating that the 2D model is also unable to produce clustering effects.

We then performed a series of simulations to examine if NGF depletion through either death, PDIF-inhibited activation, or AMH-inhibited activation alone could produce clustering. To compare spatial patterns at similar levels of NGF depletion, we evaluated Ripley’s L(r) − r when 3,000, 2,000, 1,000, 500, 250, and 100 NGFs remained, averaging the results of three independent simulations for each case. We first examined depletion through death alone by setting the NGF activation rate constant *k*_1_ to zero. Ripley’s L(r) − r values remain near zero for all levels of depletion, indicating no clustering effect (Fig. 6A, left panel). A representative spatial distribution with 100 NGFs remaining shows NGFs dispersed throughout the ovary without overt cluster formation (Fig. 6A, right panel). We next isolated PDIF-inhibited activation by setting the NGF death rate constant *k*_0_ and AMH production rate constant *k*_4_ to zero. In contrast to death alone, Ripley’s L(r) − r values become increasingly positive as NGFs are depleted to lower abundance (Fig. 6B, left panel). The increase is particularly pronounced when 250 and 100 NGFs remain, with mean values reaching approximately 2–3 and 5–6, respectively, at radii of 15–20 pixels. A representative spatial distribution with 100 NGFs remaining shows a clear pattern of NGF clustering with cluster size ranging between 10-30 NGFs (Fig. 6B, right panel). Finally, we isolated AMH-inhibited activation by setting *k*_0_ and the PDIF production rate constant *k*_2_ to zero. *k*_1_ was reduced to half its default value to prevent NGF from being depleted too quickly. Under this condition, Ripley’s L(r) − r values show similarly low value patterns as in (Fig. 6A), indicating no clustering effect (Fig. 6C, left panel). A representative spatial distribution with 100 NGFs remaining shows NGFs dispersed throughout the ovary without overt cluster formation (Fig. 6C, right panel). Together, these results indicate that PDIF-mediated feedforward inhibition of activation can produce pronounced NGF clustering, whereas death alone and AMH-mediated feedback inhibition of activation produce no clustering.

**Figure 6.**
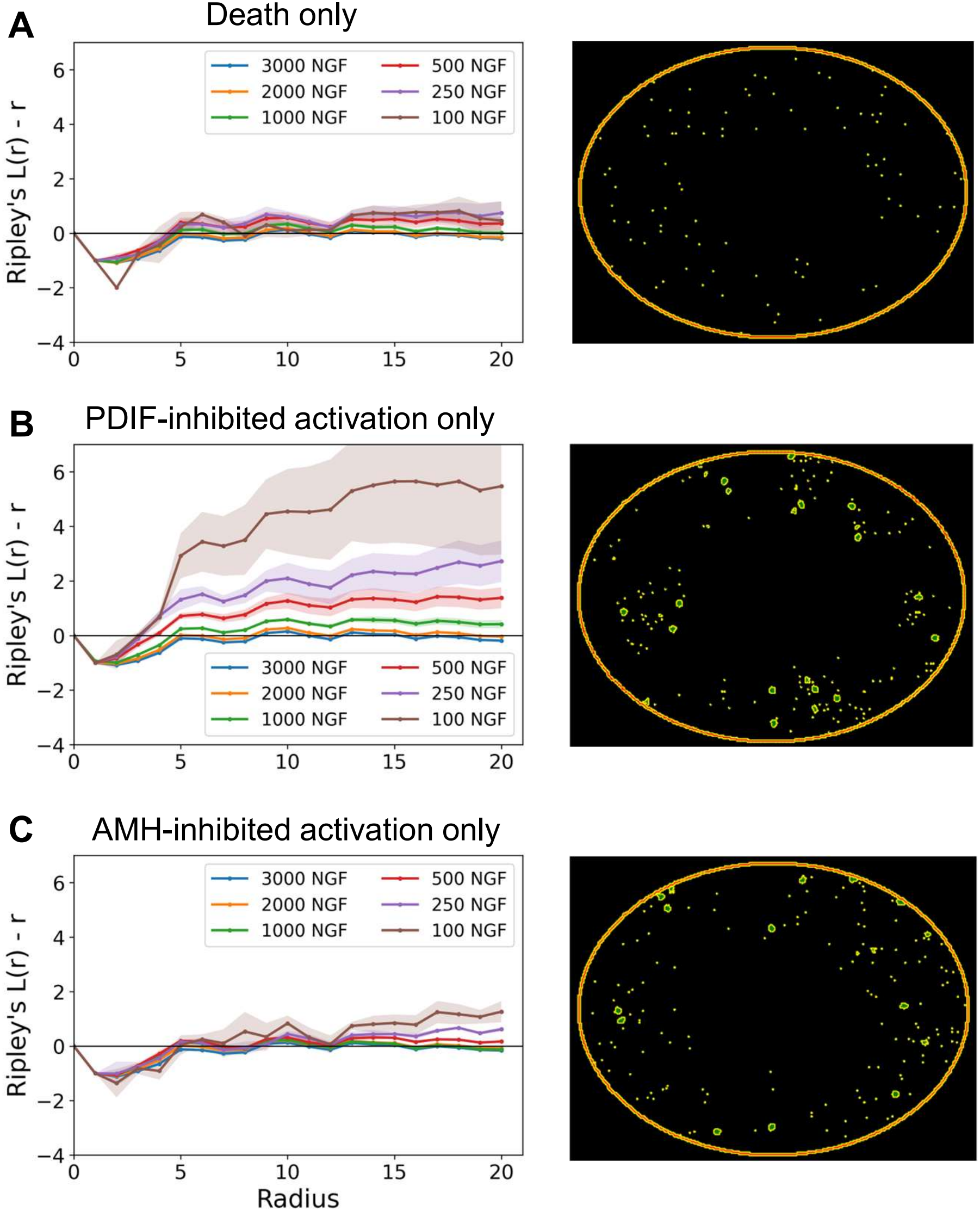
Effects of different mechanisms of depletion on NGF cluster formation in 2D ovarian aging model. **(A)** NGF death only (by setting activation rate constant *k*_1_ = 0). Left panel: Ripley’s L(r) – r values for the number of NGF remaining as indicated. Solid line: mean, shade: standard error of the mean, n = 3. Right panel: representative screenshot of the ovary with 100 NGF remaining. Small yellow dot: NGF, large green dot: GF. **(B)** PDIF-inhibited NGF activation only (by setting death rate constant *k*_0_ = 0 and AMH production rate constant *k*_4_ = 0). Same denotations as in (A). **(C)** AMH-inhibited NGF activation only (by setting death rate constant *k*_0_ = 0, PDIF production rate constant *k*_2_ = 0, and *k*_1_ = 0.5 * default *k*_1_ value). Same denotations as in (A).

## Discussion

We have presented a mechanistically based spatial model of primordial follicle depletion throughout the female reproductive lifetime by using the CompuCell3D platform. The model reproduces the nonlinear NGF depletion kinetics observed in women. Consistent with the literature, spatial stochastic simulations showed that NGFs initially deplete primarily in the cortex close to the medulla, followed by depletion propagating radially towards the ovary surface (Byskov et al. 1997, Da Silva-Buttkus et al. 2009, Faire et al. 2015, Feng et al. 2017). Our model further predicted that when PDIF dominates the inhibition of primordial follicle activation, the remaining NGFs tend to stay in clusters at older ages, a spatial pattern that has been observed in both rodent and human ovaries (Schmidt et al. 2003, Faire et al. 2015, Gaytan et al. 2015, Feng et al. 2017, Schenck et al. 2021).

### Mechanisms of radial effect and clustering

In the model, the formation of GFs from activation of NGF is regulated by NGF-secreted PDIF via an autocrine/paracrine incoherent feedforward mechanism, and by GF-secreted AMH via a paracrine negative feedback mechanism. Our simulations showed that the outward radial depletion pattern results from the action of PDIF, not AMH (Fig. 5C and 5F). PDIF secreted by NGFs in the inner cortex can diffuse towards the medulla, resulting in a lower local PDIF concentration surrounding these NGFs. In comparison, PDIF secreted by NGFs in the outer cortex, especially those underneath the surface epithelia, tends to accumulate locally to a higher concentration. Therefore, PDIF forms a radial gradient with lower inner concentrations (Fig. 4B). The inner NGFs are thus less inhibited by PDIF than outer NGFs, leading to their preferential activation to GFs. This radial pattern is consistent with a number of studies showing that primordial follicles tend to be distributed in the cortex region near the surface, whereas GFs are distributed deeper in the cortex (Byskov et al. 1997, Da Silva-Buttkus et al. 2009, Faire et al. 2015, Feng et al. 2017). Since AMH is secreted by small GFs, their preferential emergence in the inner cortex would result in higher local AMH concentrations, reducing the probability of activation of primordial follicles in the vicinity. Therefore, AMH is unlikely to be responsible for the radial depletion pattern.

Our full model was unable to produce the NGF clustering pattern at older ages. However, simulations of individual NGF-depleting processes, i.e., first-order NGF death, PDIF-inhibited NGF activation, and AMH-inhibited NGF activation, clearly demonstrated that only NGF depletion through PDIF-inhibited activation can produce clustering effects (Fig. 6). The distribution of primordial follicles in the ovarian cortex at birth is unlikely to be completely uniform. By chance, the density in some areas may be higher than other areas. The local concentration of PDIF in a higher density area will also be higher, which will reduce the activation probability of the local NGFs. In contrast, in an area where the density of NGFs happens to be lower, the local concentration of PDIF will also be lower, thus the NGFs in this area are more likely to be activated. As some NGFs are activated, fewer NGFs remain in the area. This further lowers the local PDIF concentration, thereby activating more NGFs, forming a local positive feedback or vicious cycle that accelerates the NGF depletion. As the ovary ages, NGFs in low-density areas will be depleted at a disproportionately higher rate than those in high-density areas, resulting in small NGF clusters emerging in those initial high-density areas. This clustering effect requires PDIF to be rapidly degraded after secretion to act as a short-range-acting factor. In contrast, AMH seems to play an anti-clustering role. When an area has more GFs emerging, the local AMH concentration becomes higher, which blocks nearby NGFs from being activated. Therefore, local AMH acts to equalize the clustering effect of PDIF. This anti-clustering effect, along with first-order death, may be responsible for the lack of clustering effect in the full 2D/3D models, suggesting that PDIF may play a more dominant role *in vivo* than we modeled here.

In summary, a PDIF, whose local cortex concentration is NGF density-dependent, is required for both the radial and clustering spatial patterns. Although this factor remains to be experimentally identified, its existence is highly suggested. In contrast, AMH has an anti-clustering and anti-radial effect if it stays local after secretion by GFs. However, this anti-clustering, anti-radial effect will be lost if AMH is evenly distributed within the ovarian cortex. In this scenario, AMH will be used by all primordial follicles as a global signal to sense the overall abundance of GFs in the ovary to determine how fast primordial follicles need to be activated to maintain a relatively constant supply of GFs.

The depletion of the ovarian reserve can be accelerated by chemotherapeutic drugs or environmental chemicals through different mechanisms such as increased follicle death or activation (Spears et al. 2019, Ding et al. 2022), which may lead to distinct depletion patterns. If a chemical promotes NGF death, the clustering pattern would not be as obvious as what occurs through natural aging. If a chemical promotes GF death thereby lowering AMH secretion and triggering overactivation of NGFs, the clustering pattern would be expected to become more pronounced, given the potential anti-clustering effect of AMH. Rodent studies have shown that adriamycin induces apoptosis of GFs and overactivation of primordial follicles (Wang et al. 2019). In line with this, ovaries from women treated with ABVD (adriamycin, bleomycin, vinblastine, and dacarbazine) chemotherapy showed a significantly reduced fraction of primary and secondary follicles, accompanied by a pronounced primordial follicle clustering pattern (McLaughlin et al. 2017). It cannot be ruled out that the lower fraction of GFs instead reflects treatment-induced blockade of primordial follicle activation; however, such a mechanism would not be expected to produce clustering.

### Existing spatial models

There have been a couple of modeling studies investigating the spatial aspect of follicular development. Da Silva-Buttkus et al. simulated the diffusive field of a primordial follicle-derived signal without modeling follicle death and activation. They predicted a radial gradient of the signal that increases from the inner cortex towards the ovarian surface, suggesting that the probability of activation of primordial follicles increases with their distance to the ovarian surface (Da Silva-Buttkus et al. 2009). Schenck et al. constructed a simple spatial follicle depletion model without a diffusive factor, however, the probability of follicle loss was negatively dependent on the closeness to neighboring follicles. The model predicted clustering effects of follicle depletion at older ages (Schenck et al. 2021). In comparison, our model is more complex, incorporating both PDIF and AMH as secretory diffusive fields, their inhibitory actions on primordial follicle activation, and follicle death, which recapitulates the biphasic primordial follicle depletion kinetics and to some extent the spatial patterns.

### Limitations and future directions

Due to computational limitations, our 3D ovary model simulates only around 100,000 initial primordial follicles, which is several folds lower than the estimated number of primordial follicles present at birth (Wallace and Kelsey 2010, Schenck et al. 2021). Future simulations that incorporate a larger follicle count may better capture emergent spatial phenomena and permit a more direct comparison with the human ovarian architecture. The current model does not account for age-dependent ovarian volume changes (Kelsey et al. 2013, McLaughlin et al. 2015). It has been estimated that the human ovarian volume can grow from 0.7 mL at 2 years of age to 7 mL at 20 years of age (Kelsey et al. 2013). Part of the volume growth may be attributed to cortex stroma expansion, which could increase the distances between NGFs and reduce local PDIF concentrations, potentially accelerating activation. Our model assumes homogeneous primordial follicle distribution in the cortex at birth. Studies have shown a more organized spatial distribution where primordial follicles reside along the outer region of the ovarian cortex (Sforza et al. 2003). More mature growing follicles tend to reside in the inner region of the ovarian cortex. This initial cortical configuration may alter local signaling and influence spatial pattern formation.

Genetic defects, autoimmune disorders, and as-yet-unidentified etiologies, that disrupt the molecular pathways governing primordial follicle quiescence/activation and survival, may also alter the dynamics of ovarian reserve depletion. Such alterations may accelerate ovarian aging, contributing to diminished ovarian reserve, primary ovarian insufficiency, and early menopause. The spatial ovarian model developed here may provide a computational framework for investigating how these distinct etiologies influence both the temporal dynamics and spatial patterns of primordial follicle depletion, thereby offering mechanistic insights into pathogenesis. Future work may incorporate molecular signaling pathways such as the PI3K–Akt pathway operating in the oocyte that regulate primordial follicle activation (Chen et al. 2020). Further, this model could be extended to investigate gene–environment interactions and identify biological factors that confer increased susceptibility to pharmaceutical and environmental chemical induced ovarian reserve depletion and related reproductive disorders.

### Conclusion

In conclusion, a mechanistically based spatial model of primordial follicle depletion was developed. The model recapitulates the nonlinear ovarian aging kinetics observed in women and the spatial depletion patterns when a primordial follicle-derived autocrine/paracrine factor is implemented to inhibit activation of primordial follicles.

## Funding Acknowledgements

This work was supported by the National Institutes of Health (NIH) R01ES032144, R01ES03576 6, 1OT2OD042764-01, and R01HD115810.

## Author Contributions

QZ conceived the model structure, EYY constructed and simulated the model in CompuCell3D, EYY and QZ conducted parameter justification, parameter estimation, and formal analysis of simulation results, EYY and QZ wrote the initial draft and revised the manuscript. SAM, AJG, and SX critically reviewed and revised the manuscript.

## Data Availability Statement

All MATLAB code will be available at https://github.com/pulsatility/2026-Spatial-Ovarian-Aging-Model.git.

