## Supplemental Material for "Spatial Modeling of Primordial Follicle Depletion"


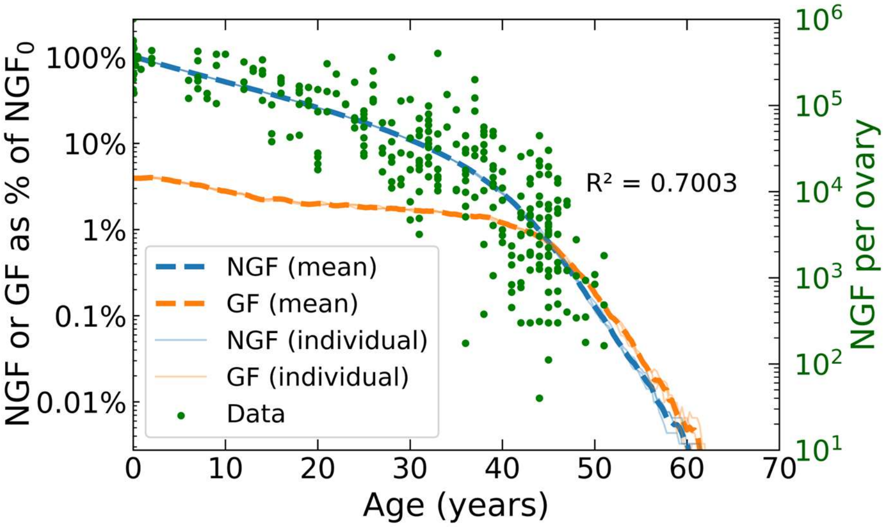


**Figure S1. Simulated dynamics of NGF and GF.** Three independent individual simulations of NGF and GF and their means are overlayed on human NGF data as indicated. The simulated NGF and GF numbers are normalized to $NGF_0$.

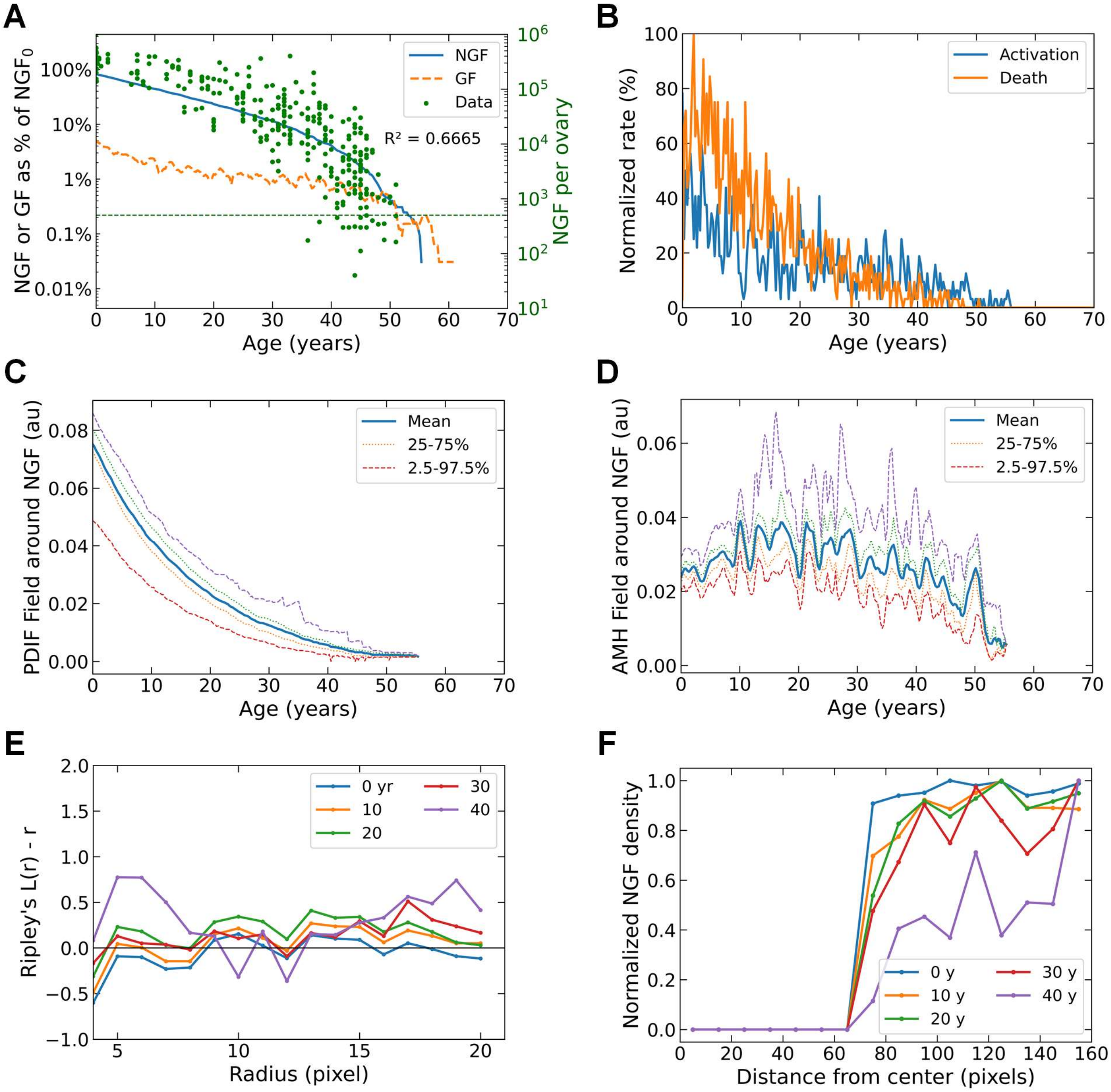


**Figure S2. Simulated dynamics and spatial patterns of NGF depletion in 2D ovarian aging model.** **(A)** Depletion of NGF and GF overlayed on human NGF data as indicated. The simulated NGF and GF numbers are normalized to $NGF_0$. **(B)** Normalized activation and death rates of NGF as indicated. **(C)** Mean and percentile range of PDIF field around each NGF as indicated. **(D)** Mean and percentile range of AMH field around each NGF as indicated. **(E)** Ripley’s L test for clustering effect and **(F)** Radial density of NGF at ages 0, 10, 20, 30, 40 as indicated. au: arbitrary unit.

### Table S1: Model equations

| Name | Equation | | |
| --- | --- | --- | --- |
| PDIF secretion rate per NGF | $R_{PDIF\ secretion}$ | $=$ | $k_2$ |
| AMH secretion rate per GF | $R_{AMH\ secretion}$ | $=$ | $k_4 * \left( k_{40} + (1 - k_{40}) * \frac{t^{n_{40}}}{{Kd_{40}}^{n_{40}} + t^{n_{40}}} \right)$ |
| Probability of NGF death per unit time | $\bar{P}_{NGF\ death}$ | $=$ | $k_0$ |
| Probability of GF death per unit time | $\bar{P}_{GF\ death}$ | $=$ | $k_3$ |
| Probability of NGF activation per unit time | $\bar{P}_{NGF\ activation}$ | $=$ | $k_1 * NGF * \left( \frac{Kd_{10}}{Kd_{10} + NGF} \right) * \left( \frac{Kd_1^{n_1}}{Kd_1^{n_1} + AMH^{n_1}} \right)$ |

### Table S2: Parameter Values

| Param | Description | Value | Unit |
| --- | --- | --- | --- |
| $NGF_0$ | Number of NGFs per ovary at birth | ~92,300 | Count |
| $GF_0$ | Number of GFs per ovary at birth | ~3,600 | Count |
| $k_0$ | Probability of NGF death per unit time | 0.00106 | 1 / MCS |
| $k_1$ | Maximum probability of NGF activation per unit time | 0.00968 | 1 / MCS |
| $k_2$ | PDIF secretion rate per NGF | 600 | Amount / MCS |
| $k_3$ | Probability of GF death per unit time | 0.0274 | 1 / MCS |
| $k_4$ | Maximum AMH secretion rate per GF | 0.17 | Amount / MCS |
| $k_{40}$ | Age-independent scaling factor for AMH secretion | 0.15 | - |
| $Kd_1$ | AMH affinity constant for inhibition of NGF activation | 0.05 | Concentration |
| $Kd_{10}$ | PDIF affinity constant for inhibition of NGF activation | 0.016 | Concentration |
| $Kd_{40}$ | Time constant for age-dependent AMH secretion | 620.5 | MCS |
| $n_1$ | Hill coefficient for AMH inhibition of NGF activation | 4 | - |
| $n_{40}$ | Hill coefficient for age-dependent AMH secretion | 3 | - |
| $k_{21}$ | PDIF diffusion coefficient | 140 | $Pixel^2$ / MCS |
| $k_{22}$ | PDIF decay rate constant | 3.2 | 1 / MCS |
| $k_{41}$ | AMH diffusion coefficient | 140 | $Pixel^2$ / MCS |
| $k_{42}$ | AMH decay rate constant | 0.04 | 1 / MCS |

Note: 1 MCS = 10 days
